# Single-Cell-Informed Comparative Analysis of Xenogeneic and Non-Xenogeneic Culture Supplements for Human Nucleus Pulposus Cells

**DOI:** 10.64898/2026.12.18.775074

**Authors:** Soumya Yadav, Ankita Sharma, Sakshi Godghase, Vaishnavi Shetye, Seema Rajwade, Simran Mujawar, Sunil Nadkarni, Rita Mulherkar, Sanjeev Galande, Satyajeet Khare

## Abstract

Intervertebral disc degeneration (IDD) is a major cause of lower back pain and functional disability. In vitro expansion of nucleus pulposus (NP) cells for cell-based therapies commonly relies on xenogeneic supplements such as fetal bovine serum (FBS), which pose ethical and safety concerns. A comparative evaluation of non-xenogeneic alternatives, including autologous serum (AS) and human platelet lysate (HPL), against FBS has not been performed. We used single-cell RNA sequencing (scRNA-seq) data to deconvolute bulk transcriptomes from the three culture conditions and characterize cellular and molecular changes relevant to xenogen-free NP cell-based therapies. Publicly available NP scRNA-seq datasets were identified from repositories and integrated to characterize changes in cellular composition and gene expression across stages of IDD. Early-stage (Grade I–II) and late-stage (Grade III–V) samples were analyzed. To evaluate culture conditions, intervertebral disc (IVD) tissue obtained from three individuals with IDD was cultured in media supplemented with FBS, AS, or HPL. Bulk transcriptomic analysis was performed to assess the representation of NP cell subtypes and expression of selected markers. Integration of three scRNA-seq datasets comprising early (n=6) and late (n=7) IDD samples revealed a reduction in homeostatic NP (HNP) cells and an increase in fibrochondrocyte NP (FNP) cells with advancing IDD. No genes reached the predefined threshold for differential expression between early- and late-stage samples at the tissue level. In vitro culture of IVD tissue resulted in an increased representation of proliferative NP populations, accompanied by a relative decrease in other cell populations. Comparison of culture conditions showed no significant differences in the estimated proportions of NP cell populations between FBS, AS, and HPL. This pilot study demonstrates changes in NP cellular composition during IDD progression and following in vitro culture, while suggesting that non-xenogeneic supplements such as AS and HPL produce cellular profiles comparable to FBS. Validation in larger cohorts and functional studies are required to establish their suitability for xenogeny-free NP cell-based therapies.

**Research highlights:**

1. Integrated scRNA-seq analysis of nucleus pulposus (NP) tissue reveals a decline in homeostatic NP (HNP) cells and an increase in fibrochondrocyte NP (FNP) cells during intervertebral disc degeneration.
2. In vitro culture enriches proliferative NP cell populations while reducing the relative abundance of other NP cell subtypes, irrespective of culture supplement.
3. Autologous serum and human platelet lysate support NP cell culture comparably to fetal bovine serum, with no significant differences in inferred NP cell composition.

**Graphical abstract:** 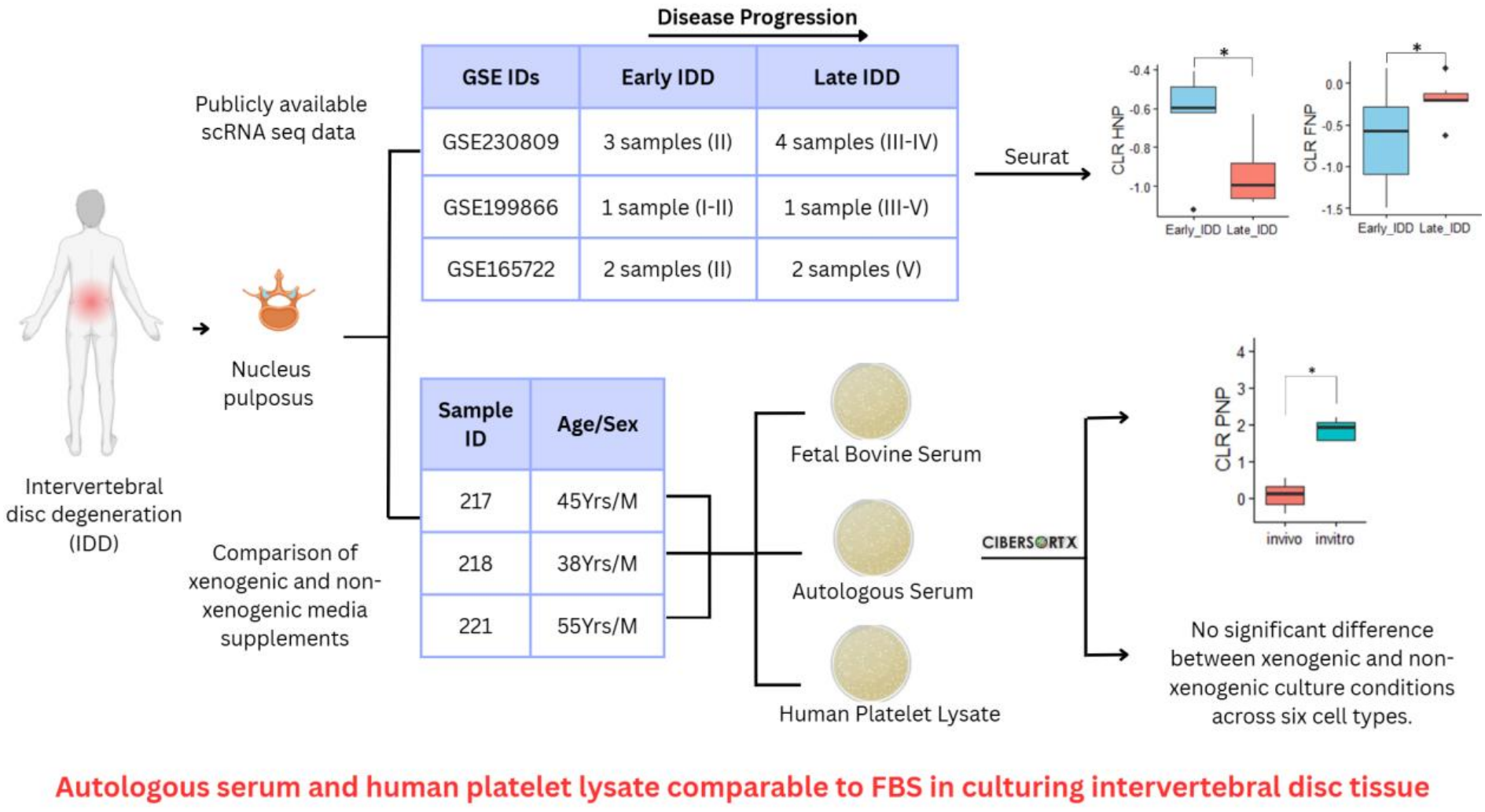

## Introduction

Intervertebral Disc (IVD) is a flat structure present between two adjacent vertebrae. Its primary function is to provide flexibility to the spine and absorb shock, along with other mechanical stress. The structure of IVD comprises three parts - nucleus pulposus (NP), annulus fibrosus (AF), and cartilaginous endplate (CE). IVDs, especially lumbar, are subject to degradation due to various reasons such as old age (Wen et al., 2022), resulting in a condition known as intervertebral disc degeneration (IDD) characterized by reduction in active cell numbers, degradation of extracellular matrix (ECM) and presence of proinflammatory cytokines (S. Wang et al., 2014). The most common symptom of IDD is extreme lower back pain (Ngnitewe Massa & Mesfin, 2018). Herniation of NP is a common type of IVD degradation. The conservative treatments for disc herniation include physiotherapy, medications (opioids), and steroidal injections (Awadalla et al., 2023). The non-conservative methods include discectomy, which refers to the removal of the herniated disc. All the above-mentioned methods provide temporary relief. Regenerative cell therapy is an emerging alternative that uses the restoring ability of the cells to repair the damaged parts of the body. The use of cell therapy helps in restoring the disc, providing long-term relief. This involves the culturing of NP cells in Fetal Bovine Serum (FBS), a xenogeneic supplement. Culturing of cells in FBS raises ethical concerns due to the extraction method (Jochems et al., 2002). Moreover, using FBS for clinical applications poses a risk of interspecies contamination (Valk & Gstraunthaler, 2017). The high-grade FBS comes with a high cost. These drawbacks associated with the use of FBS for culturing cells highlight the need for alternatives.

Human platelet lysate (HPL) (Doucet et al., 2005) and autologous serum (AS) (Stute et al., 2004) offer alternatives to FBS for culturing the cells. Studies comparing the proliferation and morphology of cells in HPL and FBS have been reported (Duarte Rojas et al., 2024; Kachroo et al., 2021; Mohammadi et al., 2016). The NP cells extracted from herniated discs have also been cultured in HPL and AS as alternatives to FBS (Mujawar et al., 2020). However, the effect of media supplements (HPL, AS, and FBS) on IVD cell proportions has not yet been systematically compared for their regeneration efficacy.

For the comparison of IVD cellular proportions, flow cytometry can be used (Bonner et al., 1972). However, the technique is dependent on availability of antibodies and is limited to known cell types. Single cell RNA sequencing (scRNA-seq) which comprises transcriptomic analysis of individual cells allows identification of novel and rare sub types without the need of antibodies (Tang et al., 2009). However, both these techniques are associated with high cost. Deconvolution of bulk RNA sequencing data offers a cheaper alternative to study cellular composition (Mortazavi et al., 2008). CIBERSORTx which is based on machine learning algorithms offers a digital cytometry analysis by the deconvolution of bulk RNA seq data (Steen et al., 2020).

We hypothesized that AS and HPL do not produce a significant difference in the cell proportions compared to FBS. We aimed to compare the proportions of cell types in the bulk RNA-seq data of three clinical samples grown in media supplemented with FBS, AS, and HPL, using CIBERSORTx. Publicly available NP scRNA seq datasets were integrated to increase the robustness of the analysis and used as reference for deconvolution. Cellular changes in IVD populations during IDD were also studied to prioritize cell types for comparison of media supplements.

## Methodology

### Tissue collection and processing

The IVD tissue was obtained from male patients aged between 35-55 years undergoing herniated disc surgery after unresponsiveness towards non-invasive treatment methods. The herniated disc tissues were collected after obtaining the necessary ethics committee approval. The disc tissues were surgically removed and collected in a petri dish, rinsed with DMEM, and transferred to a centrifuge tube for digestion with 0.2% collagenase type II (Gibco, USA) for 4 hours at 37°C. The collagenase activity was inhibited at 4°C for 10 minutes. The digested tissue was divided into three parts and transferred into separate wells of a 6-well plate (Nest, China) in DMEM supplemented with (a) 20% AS, (b) 5-10% HPL, and (c) 20% FBS (HiMedia, India) respectively.

### RNA extraction and library preparation

Confluent cell cultures were trypsinized and collected via centrifugation at 4°C at 10,000 rpm (Rota 4R, Plastocraft, India). The cells were lysed in 1 mL RNAiso plus total RNA extraction reagent (DSS Takra, India) followed by standard extraction protocol. Total RNA was suspended in nuclease free water (Ambion) followed by quantification using Qubit RNA HS system (Thermo Fisher scientific). RNA integrity (RIN) was determined using RNA 6000 Nano kit on Bioanalyzer 2100 (Agilent). RNA samples with RIN value greater than 7 were used for library preparation. RNA (500ng) was subjected to poly(A) enrichment using Magnetic Isolation Module (NEB, US) as per the manufacturer’s protocol. The libraries were purified using the HighPrep PCR Clean-up system (MagBio Genomics, USA) and quantified using the Qubit 1x HS DNA system (Thermo Fisher Scientific). All libraries were pooled in equimolar ratios and sequenced using paired-end chemistry on Nextseq 550 sequencer, (Illumina).

### Bulk RNAseq Preprocessing

FastQC (v0.11.8) was used to evaluate the quality of bulk sequencing. The sequenced reads were aligned with the human genome (hg38, GENCODE) (Frankish et al., 2019) with the help of HiSAT2 (Kim et al., 2019). BAM files were obtained and converted into a count matrix using featureCounts (Liao et al., 2014). The raw counts were then converted to CPM (Counts Per Million) which were used for deconvolution using reference single cell data as described.

### Screening for public scRNA-seq data

Screening for scRNA-seq dataset for nucleus pulposus was performed on Gene Expression Omnibus (GEO) using search terms “Nucleus Pulposus”, “Homo sapiens”, “scRNA-seq” (Edgar et al., 2002). The datasets with early and late stage samples were selected for the downstream analysis using Seurat package (v5.3.0) (Hao et al., 2024) in R (v4.5.1) (R Core Team, 2024). After preprocessing, datasets were integrated and batch effects were removed using Canonical Correlation Analysis (CCA) method [(HOTELLING, 1936)]. The clustering was performed using the Uniform Manifold Approximation and Projection (UMAP) (McInnes et al., 2018). The resulting clusters were annotated by manual functional analysis of top ten genes corresponding to each cluster. Compositional analysis of integrated scRNA seq data for comparison of cell proportions was performed. Differential gene expression analysis (DGEA) was performed on pseudo bulked data using DESeq2 (Love et al., 2014).

### Deconvolution of the bulk data

The CIBERSORTx reference file was generated using the pseudo bulked annotated Seurat object. The deconvolution was carried out with the help of CIBERSORTx (Newman et al., 2019) using the scRNA seq reference file and the CPM RNA seq bulk data. The B mode batch correction was selected and the permutations were set at 100. Cell proportions were subjected to comparative analysis as described.

### Statistical Analysis

A compositional analysis was performed to compare the number of cells between in vivo (scRNA seq) and deconvoluted in vitro conditions using PERMANOVA [(Anderson, 2017)]. The post-hoc analysis was performed using Wilcoxon test for early and late IDD stage comparison, and for comparing in vivo and in vitro cell compositions. Kruskal Wallis test was performed as a post-hoc to compare cell types across in vitro media supplements. The threshold of significance was set as 0.1, and the results were represented using boxplots (Wickham, 2009) (ggplot2, v3.5.2).

## Results

### RNA sequencing of IVD cells grown in FBS, HPL, and AS

Herniated IVD tissues collected from three male participants were cultured successfully in media supplemented with FBS, HPL, and AS. RNA extracted from the cells cultured in these media, were of good quality (RIN > 7). The quality of RNA sequencing reads was satisfactory (Phred score > 30 for 80% of the reads). The alignment percentages were also in an acceptable range (>80%) (**Supplementary data: Supplementary Table 1**). The reads were locally normalised to obtain the CPM counts, which were then subjected to deconvolution using publicly available scRNA-seq data.

### Depletion of HNPs and increase in FNPs during IDD progression

Integrative analysis was performed using three NP datasets (GSE230809, GSE199866, GSE165722) comprising of six samples of early and seven samples of late IDD stages (**Table 1**). All samples collectively contained 59602 cells and 29640 features/genes.

**Table 1:** Single-cell RNA sequencing studies in nucleus pulposus.

| **Study** | **Dataset ID** | **Stage** | **Cell number** | **Grade** | **Age** |
|---|---|---|---|---|---|
| (Swahn et al., 2024) | GSE230809 | Early | 1372 | II | 21 yrs |
|  |  | Early | 12726 | II | 27 yrs |
|  |  | Early | 6786 | II | 25 yrs |
|  |  | Late | 1204 | III-IV | 68 yrs |
|  |  | Late | 1375 | III-IV | 61 yrs |
|  |  | Late | 2867 | III-IV | 64 yrs |
|  |  | Late | 6906 | III-IV | 63 yrs |
| (Cherif et al., 2022) | GSE199866 | Early | 3953 | I-II | 20-70 yrs (mixture) |
|  |  | Late | 3676 | III-V | 20-70 yrs (mixture) |
| Tu et al. (2022) | GSE165722 | Early | 5077 | II | 63 yrs |
|  |  | Early | 4489 | II | 41 yrs |
|  |  | Late | 4637 | V | 54 yrs |
|  |  | Late | 4242 | V | 56 yrs |

After applying appropriate thresholds, sample origin bias, if any, was removed via CCA batch correction across datasets. Unsupervised clustering using UMAP resulted in a total of 19 clusters. The top ten marker genes for each cluster were identified, and used for manual annotation (**Supplementary data: Supplementary Table 2**). The clusters included chondrocyte NP cells (CNP1, CNP2, and CNP3), fibrochondrocytes (FNP), proliferative/progenitor cells (PNP1, PNP2, PNP3, and PNP4), stress NP cells (StressNP1, StressNP2, StressNP3, StressNP4, and StressNP5), immune cells (IC1, IC2, IC3, IC4, and IC5) and homeostatic NP cells (HNP) (**Figure 1A**). The compositional analysis of the six broad cell types revealed a significant reduction of HNP cells and increase of FNP cells during IDD progression (**Figure 1B**).

**Figure 1:**
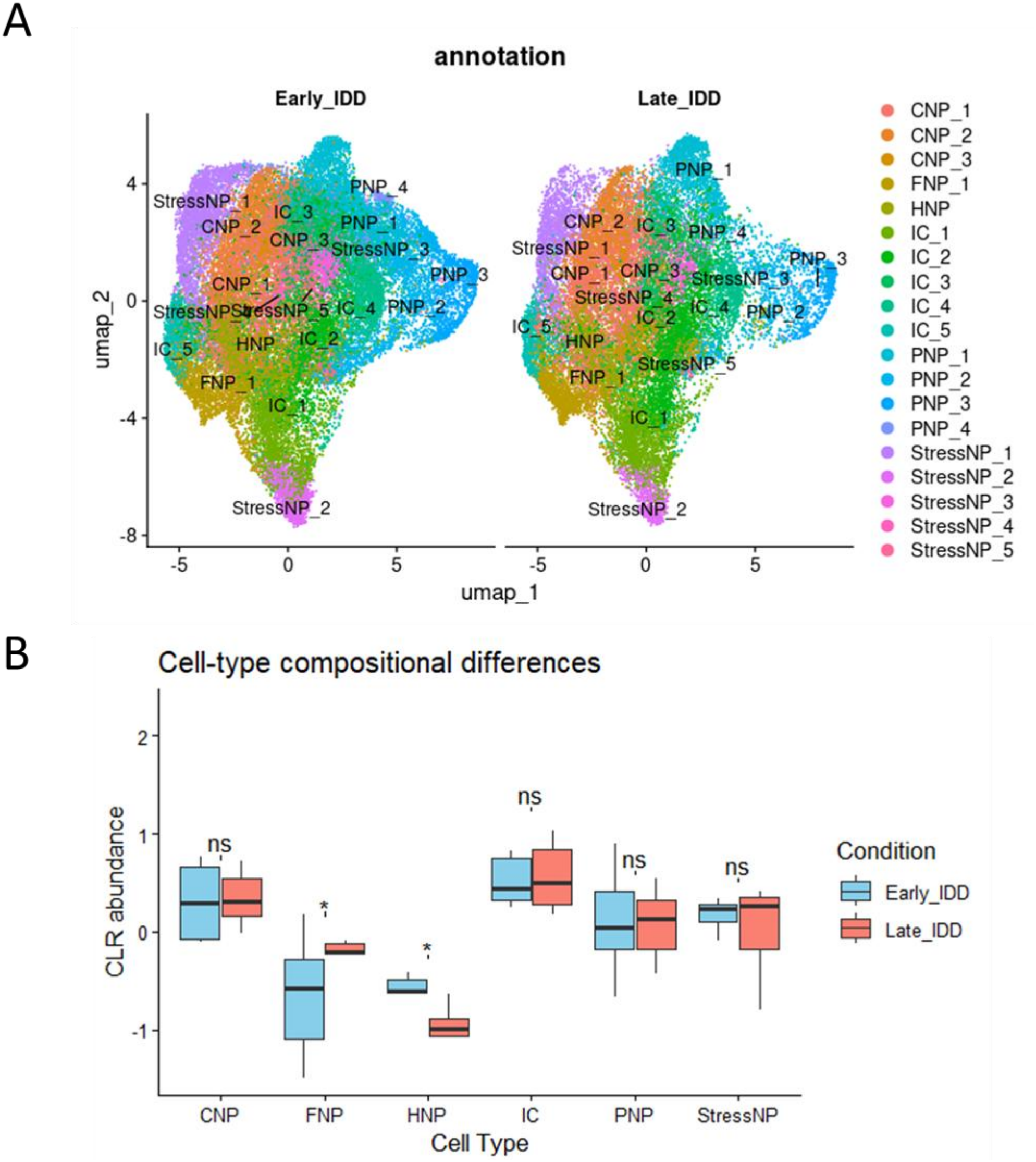
Comparison of cellular composition of nucleus pulposus (NP) in early and late stages of intervertebral disc degeneration (IDD) based on merge single cell RNA sequencing datasets. A) UMAP of early and late stages of IDD. B) Homeostatic NP cells show a significant reduction and Fibrochondrocytes NP show a significant increase during IDD. PERMANOVA followed by Wilcoxon test (* p value 0.1, n for early DD = 6, Late IDD = 7)

### CEMIP overexpression in CNPs and PNPs

To study whether the shift is accompanied by transcriptomic changes, differential gene expression analysis of the pseudo bulked integrated scRNA seq data was performed. No differentially expressed genes were identified at tissue level. However, at the cell-type level, five genes were found to be differentially expressed across seven different clusters (**Table 2**). CNPs and PNPs showed an increase in the expression of *CEMIP* gene, whereas, CNPs, PNPs, and ICs showed a decrease in the *CRISPLD1* gene expression. The ICs also showed a decrease in the expression of *PRTN3* gene. The stressNPs showed an increase in the expression of *PSG4* and *SFRP2* genes. The annotated scRNA seq data was then used as a reference file to prepare a signature matrix for deconvolution of the bulk RNA seq data.

**Table 2.** Differentially expressed genes in various clusters.

| **Cluster#** | **Annotation** | **L2FC** | **padj** | **Gene** | **Role** |
|---|---|---|---|---|---|
| 0 | CNP_1 | 4.02595784 | 0.011147 | CEMIP | Promote disease progression by degrading ECM |
| 8 | CNP_2 | -3.332613958 | 0.000194 | CRISPLD1 | Plays a role in calcium signalling regulation, tumour progression and craniofacial development |
| 9 | PNP_2 | 4.441602039 | 0.000504 | CEMIP | Depolymerization of hyaluronic acid and disrupt ECM |
| 2 | PNP_1 | -5.16533461 | 0.000356 | CRISPLD1 | Plays a role in calcium signalling regulation, tumour progression and craniofacial development |
| 4 | IC_1 | -22.19675766 | 2.00E-09 | PRTN3 | Neutrophil derived serine protease that are expressed in neutrophil granulocytes |
| 6 | IC_3 | -4.321192496 | 0.000977 | CRISPLD1 | Plays a role in calcium signalling regulation, tumour progression and craniofacial development |
| 16 | StressNP_4 | 4.907070433 | 0.02352 | PSG4 | Pregnancy specific glycoprotein encoding gene |
| 3 | StressNP_1 | 23.64531 | 3.04E-12 | SFRP2 | Crucial for cell development, differentiation |

### Deconvolution Analysis Demonstrates Comparable NP Cell Subtype Composition Across FBS, HPL, and AS Culture Conditions

The signature matrix generated with the help of scRNA seq reference, was used to deconvolute the NP cell subtype proportions in the bulk RNA seq data (**Figure 2A**). The enrichment or depletion of different cell subsets in in vitro conditions was compared with the in vivo condition (late IDD) to study the effectiveness of in vitro culture conditions. This comparison revealed significant enrichment of proliferative/progenitor cells (PNPs) (**Figure 2B**). The comparison of culture conditions (FBS, HPL, and AS) on the growth of NP subsets, especially HNPs and PNPs suggested that there is no significant difference in the populations (**Figure 2C and 2D**).

**Figure 2:**
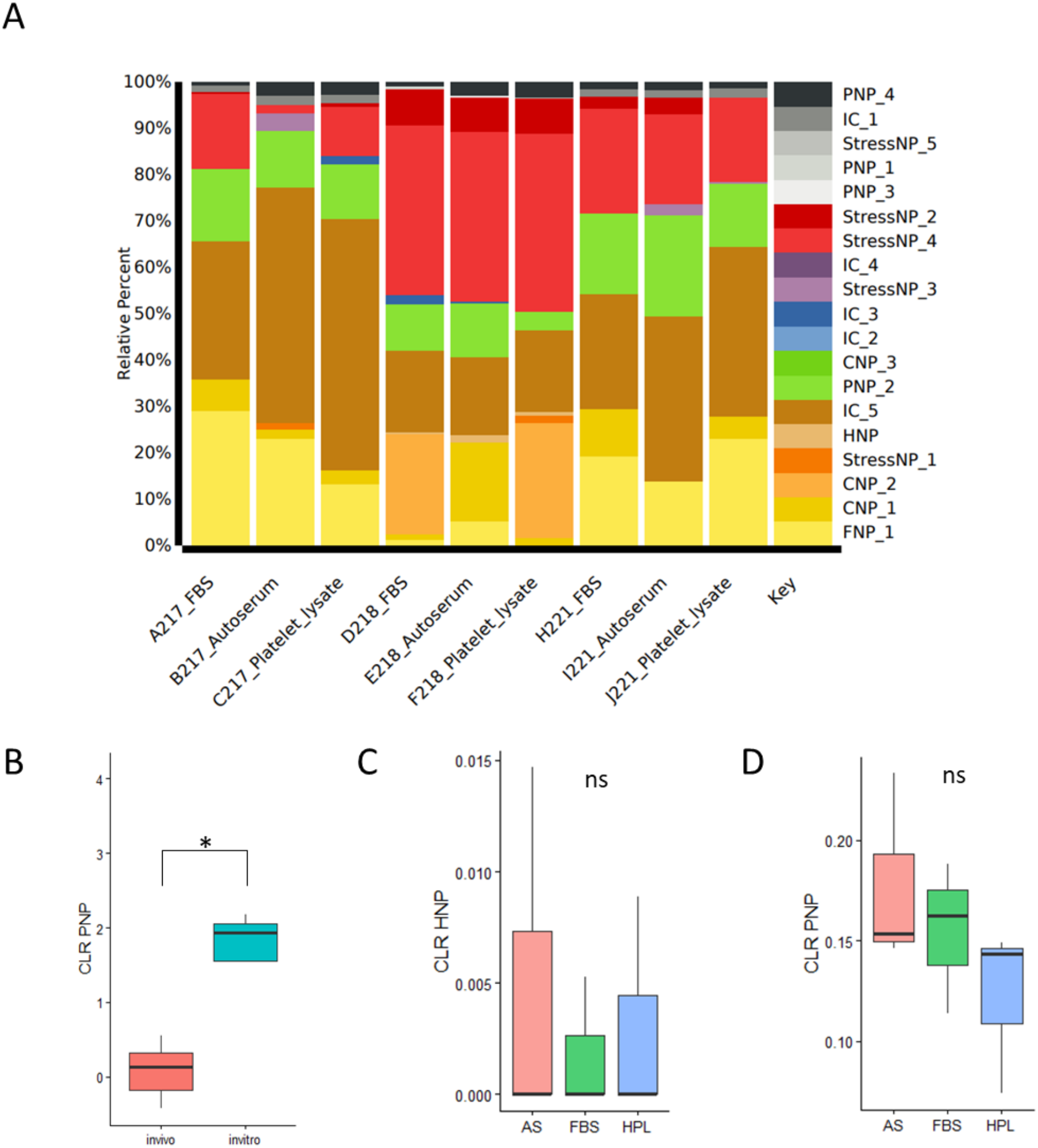
Deconvolution of bulk transcriptomic data of nucleus pulposus cells from IDD cultured in xenogeneic and non-xenogeneic media supplements using CIBERSORTx. A) Stacked bar chart representing cell proportions in each sample after deconvolution. B) Proliferative NP (PNP) cells increase in proportion during in vitro culture irrespective of the media supplement. C) The PNPs and D) Homeostatic nucleus pulposus (HNPs) cells show no significant difference across culture conditions. Statistical test: PERMANOVA followed by the Wilcoxon test for two-group and the Kruskal-Wallis test for multi-group comparison. Number of replicates: Three per culture condition. **\*** p-val 0.01.

## Discussion

In this study, we tested the non-xenogeneic supplements as alternatives to FBS to culture the nucleus pulposus (NP) cells from the intervertebral disc as cell therapy for intervertebral disc degeneration (IDD). We hypothesized that non-xenogeneic supplements such as autologous serum (AS) and human platelet lysate (HPL) are comparable to FBS in terms of regeneration efficacy, and resolve the safety and ethical concerns associated with FBS. We analysed publicly available scRNAseq data of NP cells during IDD progression to prioritize cellular differences across culture conditions. The composition of NP cells from three participants with IDD recruited in the study grown in three culture conditions (AS, HPL, and FBS) each, were studied by deconvoluting bulk transcriptomic data. We found a decrease in homeostatic NP cells and an increase in fibrochondrocyte NP cells during IDD progression. The in vitro culture showed a shift of cellular composition from homeostatic to proliferative/progenitor NP cells irrespective of the supplement. No significant difference was observed in composition of cells cultured in xenogeneic (FBS) and non-xenogeneic (AS and HPL) supplements suggesting their functional equivalence.

The severity of IDD is measured by various grading systems, the most common being the Pfirrmann grading system which is based on magnetic resonance imaging (MRI) (Pfirrmann et al., 2001). Grades I and II represent healthy or mildly degenerated discs with normal morphology whereas, grades III, IV, and V represent degenerated disc with progressive loss of water content. We integrated three datasets of NP tissues (six early stage (I-II) and seven late-stage (III-V) IDD samples) using CCA method of batch correction since it maximises shared biology correlation across datasets. We identified multiple cell types including CNPs, FNPs, HNPs, along with PNPs, Stress NPs, and ICs. Out of these subsets, PNPs, HNPs, and CNPs play a role in maintaining the disc microenvironment by producing ECM (Swahn et al., 2024). On the other hand, higher proportions of FNPs, stressNPs, and ICs are associated with IDD (Feng et al., 2023; Swahn et al., 2024; Xie et al., 2017). We observed a decrease in HNPs and an increase in FNPs during IDD progression which may indicate progressive dehydration and loss of ECM, along with fibrosis of the disc (Stretanski et al., 2025). The increase in FNPs has been shown by two studies used in this integrated analysis (Swahn et al., 2024; Tu et al., 2021), whereas, a decrease in HNPs has been reported by one (Swahn et al., 2024). The third study (Cherif et al., 2022) did not explicitly analysed changes in cell proportion in NP cells during IDD progression. The changes in PNPs, stem cells, and homeostatic fibroblasts reported by Swahn et al. (2024), and changes in adhesion NPs reported by Tu et al. (2021) were not observed by us. The differences in the markers used for annotation, and the biological differences across the datasets may have contributed to the variations between the integrated and individual datasets.

Differential gene expression analysis on pseudo bulked scRNAseq data did not reveal significant changes in gene expression during IDD progression. Cellular level DGEA revealed five DEGs across seven clusters with no DEGs identified in HNPs and FNPs. PNPs and CNPs showed an increase in expression of *CEMIP* gene (**Table 2**). *CEMIP* is a cell migration inducing protein known to promote IDD by degrading hyaluronic acid in NP tissue. The overexpression of *CEMIP* has been reported in NP cells (Shu et al., 2025). In this study, we have identified NP cell subtypes that overexpress this gene. The proliferating/progenitor cells are known to undergo epithelial-mesenchymal transition (EMT) to migrate for tissue regeneration during IDD (P. Wang et al., 2025). The *CEMIP* overexpression might act as a molecular enabler for this migration. The four other genes found to be dysregulated in IDD (*CRISPLD1, PRTN3, PSG4, SFRP2*) have not been reported so far and need further investigation.

Since the molecular changes during IDD progression observed at cell-type level did not emerge at tissue level, only cellular composition differences were used to compare xenogeneic and non-xenogeneic supplements. Cellular composition of IVD cells extracted from the participants with IDD cultured in vitro was studied by deconvolution of the bulk transcriptomic data using CIBERSORTx. A comparison between cellular composition of late-stage IDD tissue and IVD cells extracted from the participants with IDD cultured in vitro revealed a significant increase in PNPs. The increase in PNPs suggests that in vitro conditions support the growth of NP cells irrespective of the media supplementation. A comparison of xenogeneic (FBS) and non-xenogeneic (HPL, AS) media supplements did not reveal significant differences in cell proportions (Supplementary data: Supplementary Tables 3 and 4). These preliminary findings suggest that HPL and AS can be used as an alternative to FBS.

### Strengths and limitations

To the best of our knowledge, this is the first study to systematically compare the efficacy of media supplements for cell therapy for disc herniation using integrated scRNA seq datasets as reference. This is also the first study to perform differential gene analysis at cell-type level. We used bulk RNA sequencing data and deconvolution algorithms, which significantly reduced the cost as compared to flow cytometry and scRNA-seq. However, the study was performed on only three biological replicates, which may have increased the possibility of false-negative results. Also, a comparison of the three supplements for their effect on cell proliferation and cell death has not been assessed by us.

## Conclusion

The present study offers a systematic evaluation of HPL and AS as potential substitutes of FBS for in vitro culture of nucleus pulposus cells from herniated intervertebral disc tissue. In the three media conditions, we cultured three herniated IVD tissue samples and then used bulk RNA sequencing and computational deconvolution, a less expensive alternative to single-cell methods, to estimate cell subtype proportions. There were no significant differences in cell composition between culture conditions, indicating that the choice of media supplement does not greatly affect the growth or relative abundance of NP cell subtypes in vitro. These findings offer strong evidence for the usage of HPL and AS as ethical, clinically compatible, and cost-effective alternatives to FBS for NP cell culture. Future studies should use larger patient cohorts to increase statistical power and generalisability and directly quantify cell proliferation and death using complementary functional assays including flow cytometry-based live/dead staining, EdU incorporation and Annexin V apoptosis profiling to improve on these observations.

## Acknowledgments

We thank the participants for their contribution in the study.

