## Supplementary data for "Single-Cell-Informed Comparative Analysis of Xenogeneic and Non-Xenogeneic Culture Supplements for Human Nucleus Pulposus Cells"

**Short title**: Non-xenogeneic supplements for IVD regeneration

**Supplementary Table 1:** RNA sequencing quality and alignment.

| RNA seq file name | No. of reads | Read length | Alignment percentage |
| --- | --- | --- | --- |
| A217_FBS_R1 | 22676536 | 35-76 | 83.64 |
| A217_FBS_R2 | 22676536 | 35-76 | |
| B217_AS_R1 | 15889210 | 35-76 | 92.72 |
| B217_AS_R2 | 15889210 | 35-76 | |
| C217_HPL_R1 | 24981843 | 35-76 | 89.88 |
| C217_HPL_R2 | 24981843 | 35-76 | |
| D218_FBS_R1 | 18605130 | 35-76 | 94.60 |
| D218_FBS_R2 | 18605130 | 35-76 | |
| E218_AS_R1 | 19458728 | 35-76 | 88.52 |
| E218_AS_R2 | 19458728 | 35-76 | |
| F218_HPL_R1 | 19514707 | 35-76 | 84.59 |
| F218_HPL_R2 | 19514707 | 35-76 | |
| H221_FBS_R1 | 18455091 | 35-76 | 94.98 |
| H221_FBS_R2 | 18455091 | 35-76 | |
| I221_AS_R1 | 19115139 | 35-76 | 90.53 |
| I221_AS_R2 | 19115139 | 35-76 | |
| J221_HPL_R1 | 17234336 | 35-76 | 85.18 |
| J221_HPL_R2 | 17234336 | 35-76 | |

**Supplementary Table 2:** Top markers identified for each cluster using SEURAT.

| Cluster # | Gene 1 | Gene 2 | Gene 3 | Gene 4 | Gene 5 | Gene 6 | Gene 7 | Gene 8 | Gene 9 | Gene 10 |
| --- | --- | --- | --- | --- | --- | --- | --- | --- | --- | --- |
| **C0** | PRG4 | ABI3BP | INHBA | F13A1 | PRELP | OGN | COL2A1 | FGFBP2 | FMOD | TIMP3 |
| **C1** | COL1A1 | COL3A1 | POSTN | ASPN | COL5A1 | COL1A1 | TNC | MXRA5 | COL5A2 | LOXL2 |
| **C2** | LRRC75A | RPL31 | RPS29 | RPS20 | STMN1 | HMGA1 | RPL38 | RPL37A | RPS21 | RPS6 |
| **C3** | CHI3L1 | CHI3L2 | KCNK15 | CCN5 | PLTP | GPX3 | GDF15 | CLU | FBLN1 | MGP |
| **C4** | CXCR4 | CSF3R | SLC25A37 | PTPRC | CHD1 | G0S2 | KDM6B | HCLS1 | PLEK | PLAUR |
| **C5** | CXCL1 | IL1B | CXCL8 | AQP9 | GPR65 | BCL2A1 | TLR2 | C5AR1 | HCAR2 | OSM |
| **C6** | LGMN | HLA-DPB1 | CTSB | HMOX1 | S100A3 | SBSN | UCHL1 | SLC22A18 | CD68 | CAPG |
| **C7** | FOS | AKAP12 | CRISPLD1 | GREM1 | EGR1 | PPP1R10 | ID1 | PARP14 | MAF | AHNAK2 |
| **C8** | MGP | C2orf40 | CLEC3A | FGFBP2 | S100B | SCRG1 | FRZB | RBP4 | ECRG4 | MSMP |
| **C9** | CDCA3 | TK1 | CDKN3 | CENPM | BIRC5 | PBK | UBE2C | HAS2 | PTTG1 | PCLAF |
| **C10** | CRISP3 | MMP8 | CD177 | S100A12 | MMP9 | PGLYRP1 | CYBB | PADI4 | S100A8 | LTF |
| **C11** | MAFB | LPL | SLC7A8 | PLXDC1 | OLFML2B | ENC1 | FABP5 | LTC4S | SORCS2 | MSMP |
| **C12** | MEG8 | AC006058.1 | NEK10 | MEG3 | LINC00472 | LINC00342 | AC048341.1 | GARS-DT | SNHG14 | NEAT1 |
| **C13** | MT1G | MT1H | MT1F | MT1X | MT1E | MT1M | MT2A | SELK | HILPDA | C16orf13 |
| **C14** | MKI67 | HIST1H1B | KIF15 | TOP2A | ESCO2 | HJURP | HMMR | BUB1B | ASPM | CCNA2 |
| **C15** | SLPI | FRZB | C2orf82 | LECT1 | CD24 | COL9A3 | MIA | BEX2 | CRISPLD1 | FBXO2 |
| **C16** | DHCR24 | AC106707.1 | HRK | ZNF469 | CPA4 | AC012146.1 | AC099066.2 | PIK3R2 | PPP1R14B-AS1 | SEPTIN9 |
| **C17** | TRIB3 | KCNG1 | SH3BGR | CAMTA2 | GOT1 | GDF15 | UNC5B | PSAT1 | BEX2 | ATF5 |
| **C18** | PBK | CDC20 | UBE2C | TMEM158 | UBE2T | UBE2S | CLDN11 | CDKN3 | HMGA1 | PCLAF |

**Supplementary Table 3:** Statistical analysis of deconvoluted cell proportions cultured in xenogeneic (FBS) and non-xenogeneic (AS and HPL) media supplements using PERMANOVA

| | Df | SumOfSqs | R2 | F | Pvalue |
|---|---|---|---|---|---|
| **Model** | 2 | 207.48 | 0.12498 | 0.5048 | 0.686 |
| **Residual** | 6 | 1452.56 | 0.87502 | | |
| **Total** | 8 | 1660.03 | 1.00000 | | |

**Supplementary Table 4:** Pairwise Kruskal Wallis test between xenogeneic and non-xenogeneic media supplements

| Sr No | Cell Type | pvalue |
|---|---|---|
| 1 | FNP | 0.8371284 |
| 2 | CNP | 0.3932407 |
| 3 | StressNP | 0.9565287 |
| 4 | IC | 0.6703200 |
| 5 | PNP | 0.2881009 |
| 6 | HNP | 0.9391828 |
